# Nutrient dependency of aging in *Escherichia coli* bacteria

**DOI:** 10.64898/2026.12.03.771096

**Authors:** Elina G. Schmitt, Arpita Nath, Audrey M. Proenca, Murat Tuğrul, Ulrich K. Steiner

## Abstract

Senescence, the decline in reproduction and increase in mortality with age, should be slowed under benign conditions (the enrichment hypothesis). In contrast, nutrient restriction has positive effects including lifespan extension in many eukaryotes (the caloric restriction hypothesis). Whether either pattern holds in bacteria is unclear. We used a mother machine microfluidic device to follow single *Escherichia coli* cells for 24 h in a complex rich medium (LB) and two minimal media (M9 and M9+), the former resembling rich conditions, the latter caloric restricted conditions. We quantified growth, division, cell size, mother–daughter asymmetry, and the accumulation of protein aggregates (DnaK-msfGFP) as a proxy for damage. We found no decline in growth or division with age in any medium. Instead, negative senescence was seen for growth rates with age in LB. Daughter cells increased their division rates faster than mothers, which increased mother–daughter asymmetry, most strongly in LB. Protein aggregates were more frequent, larger, and grew faster in LB, explaining why mother cells became larger at division with age. These results provide mixed support for the enrichment hypothesis and none for a caloric restriction benefit as negative senescence in *E. coli*, particularly under nutrient-rich conditions, was accompanied by greater damage accumulation. However, different mechanisms of negative senescence are suggested compared to previous explanations brought forward for eucaryotic organisms. We suggest that the absence of key eukaryotic nutrient-sensing pathways in bacteria (e.g., mTOR, IGF-1, AMPK) may explain why caloric restriction does not slow senescence in *E. coli*.

## Introduction

Senescence, the process of aging, is the gradual decline in function with age (Finch & Kirkwood, 2000; Kirkwood, 2005). This decline is driven by the progressive accumulation of molecular and cellular damage over an individual’s lifetime (López-Otín *et al*., 2013). Theory predicts that senescence should express itself demographically as increased mortality and lowered reproduction with age (Hamilton, 1966) but empirical senescence patterns are more diverse across the tree of life (Jones *et al*., 2014). How this decline in function is influenced by the environment, for instance by nutrient availability, remains debated (Dato *et al*., 2016).

On the one hand, benign, nutrient-rich conditions should lower cell-intrinsic nutrient limitations and thereby slow the accumulation of damage. Consequently, we expect high growth and reproduction in combination with a low rate of aging (Fig. 1). We name this line of argument the enrichment hypothesis, it has also been referred to stress hypothesis, as cell-intrinsic oxidative stress, triggered by extrinsic environmental stress, is assumed to play a major role in aging (Pérez *et al*., 2009). These arguments align with the general understanding that longevity increases under benign environmental conditions, as predicted by George Williams (Williams, 1957). High extrinsic mortality, caused by limiting environments, should lead to lowered life expectancies and increased rates of aging (Williams, 1957). However, high extrinsic mortality does not necessarily lead to the evolution of increased rates of aging unless the selective forces imposed by the extrinsic environment are age specific (Abrams, 1993; Caswell, 2007). An age-specific increase in intrinsic damage accumulation under limiting environments, or non-linear fitness effects of constantly accumulating damage, could be sufficient to cause age-specific selection and lead to the evolution of increased senescence.

**Fig. 1:**
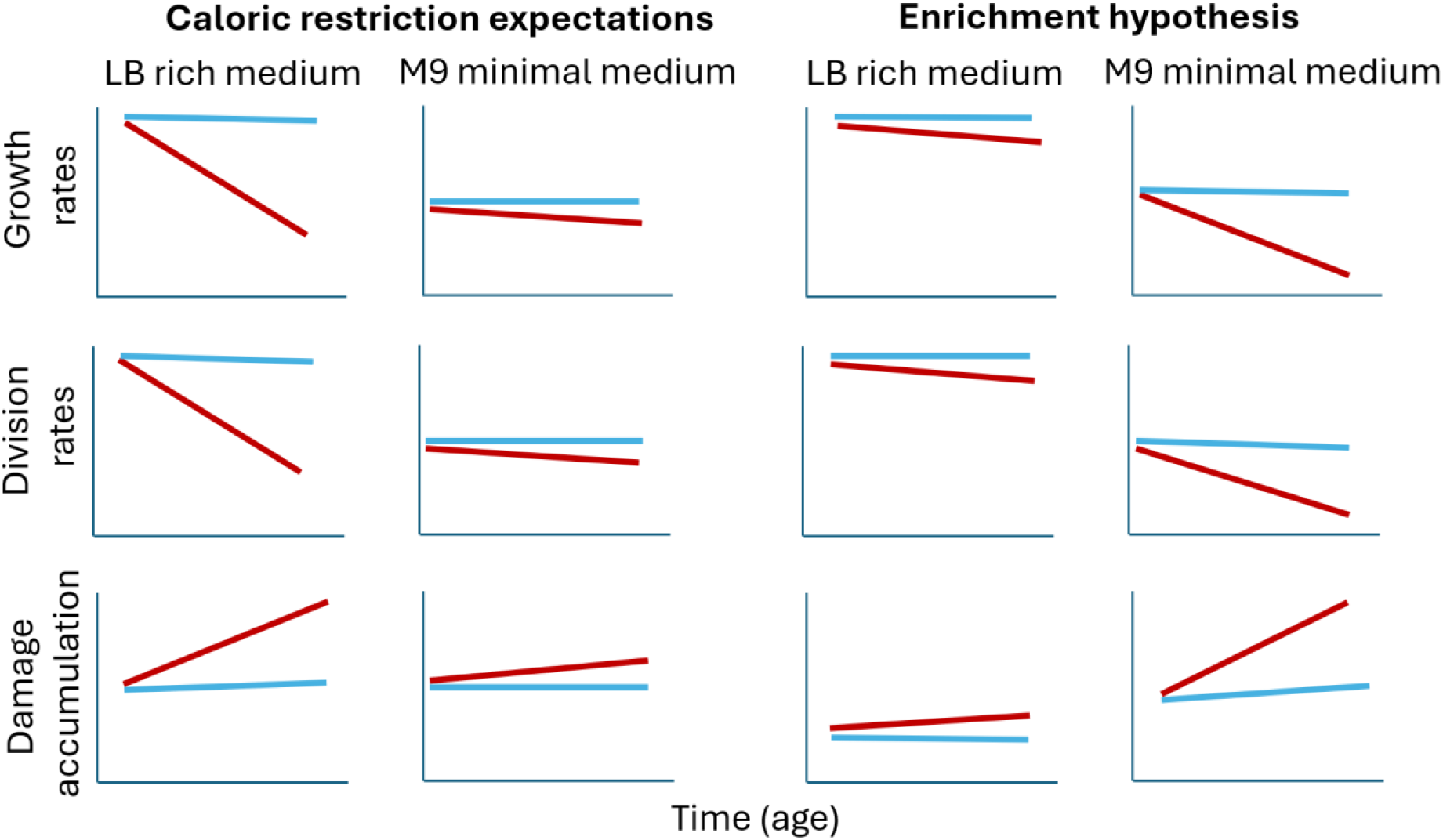
Conceptual expectations for growth rate, division rate and damage accumulation over time (age) in mother (red lines) and daughter (blue lines) cells under rich (LB) medium and minimal (M9) medium. The **caloric restriction** hypothesis (left) predicts slower damage accumulation and weaker functional decline in mothers with age. Further it predicts slower widening of the mother–daughter asymmetry (gap between red and blue lines) in M9 than in LB, whereas the **enrichment hypothesis** (right) predicts the opposite (slower senescence and damage accumulation under benign LB conditions).

On the other hand, nutrient restriction, also referred to as caloric restriction or dietary restriction, has been shown to increase lifespan in many organisms, from yeast, worms, and flies to mice (Fontana *et al*., 2010; Dato *et al*., 2016). Metabolic, nutrient-sensing, and signaling pathways, such as insulin (Ins/IGF1-like) or TOR, can modulate lifespan so that it increases when nutrients are limited. This lifespan-enhancing effect of caloric restriction applies to non-starvation conditions, whereas under starvation lifespan is still shortened (Fontana *et al*., 2010). Nutrient-restricted lifespan extensions are assumed to be triggered by a shift in metabolism from growth to maintenance, which slows growth and division and results in slowed senescence and a low rate of aging. (Skinner & Lin, 2010). Many of the documented lifespan extensions under nutrient restriction come at the cost of reduced reproduction and, in part, reduced fitness, as the organisms leave fewer offspring despite prolonged longevity (Fontana *et al*., 2010).

In bacteria such as *Escherichia coli*, aging has been shown for both reproduction, where growth and division rates decline with age, and survival (Lindner *et al*., 2008; Wang *et al*., 2010; Steiner *et al*., 2019; Steiner, 2021). Under severe glucose limitation, elevated levels of stress can be detected through an increased transcription signal of the general stress response regulator RpoS (Tuğrul *et al*., 2025). Starvation conditions imposed by severe glucose limitation also reduce growth and division rates and increase mortality (Tuğrul *et al*., 2025), all of which are expected responses. Aging in bacteria has further been evaluated through the functional asymmetry between an aging mother cell and a rejuvenated daughter cell, where mothers grow more slowly and divide less frequently than daughters (Lindner *et al*., 2008; Proenca *et al*., 2024). Under nutrient-limited conditions, a lower level of mother–daughter asymmetry is expected, as overall metabolic activity should be reduced, while under nutrient-rich conditions increased asymmetry among mother–daughter pairs is expected (Watve *et al*., 2008) (Fig. 1). If asymmetry is related to the level of aging, because mothers age and daughters rejuvenate through asymmetric division, then lowered nutrient availability should lead to reduced asymmetry (Fig. 1). Empirical evidence suggests that bacteria indeed divide more symmetrically under caloric restriction, but increased symmetry was not consistently related to a reduced growth rate, as would be expected (Watve *et al*., 2008). Further, levels of asymmetry in bacteria, which indicate aging and rejuvenation, might depend on environmental context (Tuğrul *et al*., 2025) and might not be fixed at an optimum, as predicted by some models (Watve *et al*., 2006; Evans & Steinsaltz, 2007; Blitvić & Fernandez, 2020) and suggested for constant nutrient conditions (Steiner *et al*., 2025). These theoretical and empirical explorations often describe extreme (starvation) conditions, whereas the lifespan-enhancing effects of caloric restriction might only be detectable between *ad libitum* and moderately reduced caloric conditions, that is, non-starvation conditions (Fontana *et al*., 2010).

Here, we explored growth and division senescence patterns and mother–daughter asymmetry in exponentially growing single-cell *E. coli* bacteria in a complex rich medium (LB), in minimal media (M9) and in supplemented minimal media (M9+). In addition to growth and division, we recorded the progressive aggregation of misfolded proteins with age as a proxy for damage (Winkler *et al*., 2010). We expected that the rich medium mirrors benign, *ad libitum* conditions, while the minimal media resemble reduced nutrient availability without starvation effects. If caloric restriction enhances longevity and slows senescence, growth and division should slow less with age, and damage should accumulate more slowly in minimal media than in complex medium. In addition, mother–daughter asymmetry should be reduced in minimal media. If, instead, caloric restriction triggers increased cell-intrinsic limitations, it should enhance senescence, and we predict a stronger decline in growth and division and increased mother–daughter asymmetry with age (Fig. 1). Note, we focus on non-starvation condition that sustains steady-state exponential growth and avoids conditions where bacteria cells are driven into stationary phase and growth arrest, conditions associated with drastic shifts in metabolisms. Studying life span extensions under such starvation conditions of stationary phase cells have been explored (Skinner & Lin, 2010), but might provide limited comparison to caloric restriction effects in multicellular eucaryotes.

## Materials and methods

### Bacterial strain and growth media

We used the *E. coli* strain MG1655 Δ*lacY dnaK-msfGFP*, which has been employed in previous studies and originated from Abram Aertsen’s lab at KU Leuven (Govers *et al*., 2018; Wagener *et al*., 2025). This strain expresses a DnaK-msfGFP (monomeric superfolder GFP) fusion protein, which allows quantification of protein aggregate formation. Before the start of the experiment, we picked a single colony from an LB agar plate and grew it overnight as a batch culture in each of three media at 37 °C with agitation. From these three overnight cultures (one per medium), we diluted 150 µL into 15 mL of fresh medium and grew cells at 37 °C for 1h in LB and 2 hours in M9 and M9+ to have similar optical densities (OD₆₀₀) at which the cells were in the exponential growth phase. After loading the cells into the mother machine microfluidic device (Wang *et al*., 2010), we supplemented the growth medium with 1 µg/mL propidium iodide (PI) and 0.075% Tween 20 (Sigma-Aldrich). PI facilitates the detection of cell wall lysis (cell death), as it emits a strong red fluorescent signal when bound to DNA. We used Tween 20 to prevent cell adhesion inside the device. Throughout the microfluidic experiments, the temperature was kept constant at 37 °C in an incubation chamber (PeCon TempController 2000-1).

The three growth media were the complex medium lysogeny broth (LB: 10 g/L tryptone, 5 g/L yeast extract, 5 g/L NaCl); the minimal medium M9 (1× M9 salts, 2 mM MgSO₄, 0.1 mM CaCl₂, supplemented with 0.4% glucose and 0.2% casamino acids); and M9+, with the same base as M9 but supplemented with an additional 0.2% glucose and 1% casamino acids, following Hashimoto et al. (Hashimoto *et al*., 2016).

### Microfluidic device design and loading

The mother machine microfluidic device allows time-lapse imaging of individual cells growing in exponential phase over many divisions inside a highly controlled environment (Wang *et al*., 2010). Cells grow in closed-end wells. The cell at the closed end of a well is considered the mother cell because it inherits the old cell wall (old pole) over multiple divisions. Its new-pole offspring, which are washed out of the well into a flow channel within a few divisions, are the daughter cells. For more details on the microfluidic chip and its fabrication, see previous publications (Jouvet *et al*., 2018; Steiner *et al*., 2019; Kollerová *et al*., 2024; Proenca *et al*., 2024; Wagener *et al*., 2025).

To load the microfluidic chip, we centrifuged the exponentially growing batch cultures and resuspended the resulting pellet in 200 µL of the respective medium (LB, M9, or M9+). We injected the high-density suspension into the flow channels and loaded cells into the growth wells by centrifuging the chip. Thereafter, the chip was connected to a peristaltic pump that generated a constant flow of medium at 200 µL/h. The chip was placed in the microscope’s temperature-controlled incubation chamber (PeCon, set to 37 °C) for the duration of each experiment.

### Microscopy and image acquisition

We captured time-lapse images with a DS-Qi2 camera connected to an inverted microscope (Nikon Eclipse Ti2) equipped with a 100× oil objective. For each experiment, we selected ∼24 fields for automated image capture at 2 min intervals (30 ms exposure time). GFP and RFP fluorescence imaging (400 ms exposure and 8% intensity) was set to 10 min intervals to reduce phototoxic stress while still providing sufficient data. Each medium condition was independently replicated twice, and the experiments were replicated three times on different days.

### Image processing

We first applied chromatic shift corrections and background subtraction (rolling ball radius = 12 px) to the fluorescence images in ImageJ. Subsequent image analysis was done on the High-Performance Computing platform at FU Berlin (Bennett, 2020) using the software Deep Learning for Time-lapse Analysis (DeLTA) (Lugagne *et al*., 2020), which had been trained on data from our experimental setup. Phase contrast images were used for cell segmentation and tracking. The DeLTA output was converted into R data serialization files and visually inspected for quality control. The data were then run through a custom R script to correct tracking errors. We removed partially captured wells and cropped wells where severe tracking and segmentation errors occurred. Where necessary, we made some manual corrections with the same custom R script (Proenca *et al*., 2024). We converted pixels to micrometres such that 20 px ≈ 1 µm (Proenca *et al*., 2024).

### Quantification of bacterial growth and division

Based on the processed images, we quantified cell elongation rates for mother and daughter cells between consecutive divisions, i.e., from birth to the next division. Mother cell age was recorded in chronological order. However, mother cells were not of actual age 0 at the start of the experiment, because data recording began with a delay due to cell loading and setting up the microfluidic device, and because the loaded cells originated from an exponentially growing population. Cell elongation (growth) rates were calculated as the slope of log cell length over time between each division event, and division rate as the inverse of interdivision time (generation time). Filamentous cells, which continue to grow but do not divide, were excluded when they exceeded a medium-specific 95th percentile cutoff. We also excluded time points past 24 h to avoid unbalanced right-censoring among experiments. All data came from 236 cell lineages for LB, 329 for M9, and 286 for M9+. From these data, we determined cell size, cell growth (elongation rate), division rate, and generation time.

### Quantification of dispersed fluorescence and protein aggregates

To determine the damage load per cell, we quantified intracellular protein aggregates by DnaK signal intensity. To do so, we took the first fluorescence image after each cell division and measured the GFP brightness of each pixel within the area of the cell. GFP signal intensity was measured in arbitrary units (a.u.), with the same fluorescent light excitation settings for all experiments. To determine the size of the aggregates, we quantified the mean GFP fluorescence intensity across the cell and identified fluorescent peaks within each cell (R function findpeaks). Only peaks that exceeded a 25% threshold between peak height and background fluorescence were considered, in order to eliminate false negatives and positives. In this way, we measured the occurrence of aggregates in a cell, aggregate length, and the ratio of aggregate length to cell length, which indicates the proportion of the cell taken up by the aggregate.

## Statistical analysis

All statistical analyses were performed in R (version 2026.07.1). The analyses included mother cells and their immediate new-pole offspring (daughters), referred to as cell type. We used model selection based on Akaike’s Information Criterion (AIC) to differentiate the support for competing models (Burnham & Anderson, 1998), and interpreted a ΔAIC > 2 as substantially better support. Patterns were tested using generalized additive models (GAMs; R package mgcv) to allow for non-linear responses with age (time.of.birth). Within each set of compared models, the best-supported model was evaluated using diagnostic plots from the package DHARMa (Hartig, 2016).

To analyse growth rates, cell length at birth, and cell length at division, we used GAMs with normally distributed residual errors and evaluated the effects of cell type, medium, and age (time.of.birth) and the interactions among these parameters (Tables S1, S4, S5). For division rate and generation time, we used GAMs with gamma-distributed residual errors (log link function) (Tables S2, S3). We analysed fluorescence patterns of protein aggregates (Fig. 3) using a binomial error structure (logit link) for aggregate occurrence (Fig. 3a–c, Table S6) and normally distributed residual errors for absolute and relative aggregate length (Fig. 3d–i, Tables S7, S8). In these GAMs, age (time.of.birth) was modelled as a non-parametric smooth function, while cell type (mother vs. daughter) and medium (LB, M9, M9+) entered as categorical factors. Across traits analyzed in both cell types (Tables S1–S6), we compared candidate models with a single shared age smooth across all groups (Models 12–15), separate age smooths by cell type and/or by medium (two-way interactions; Models 5–11), and separate age smooths for each cell-type-by-medium combination (three-way age - cell type - medium interaction; Models 1–4). For aggregate traits analyzed only in mother cells (Tables S7–S8), we compared medium-specific age smooths (age - medium interaction; Model 1) against a shared age smooth (Models 2–3). Finally, we computed GAMs to analyze the relationship between relative aggregate length and growth rate among the three media using normally distributed residual errors across the age (time.of.birth) (Table S9). Detailed model estimates for comparison are provided in the Supplementary Materials.

## Results

We tested for senescence and damage accumulation in *E. coli* under the expectation that the decline of function would accelerate with age. We compared patterns under nutrient-rich conditions (enrichment hypothesis; Fig. 1) and nutrient limited conditions (caloric restriction hypothesis). To do so we tracked single-cell mother and daughters over 24 h in a microfluidic mother machine across rich (LB) and minimal (M9) and minimal enriched (M9+) media. We used a total of 56,137 division events across all three media (LB: 9,581 mothers and 10,118 daughters; M9: 9,659 mothers and 10,303 daughters; M9+: 7,901 mothers and 8,575 daughters). The lower number of division events for mothers results from the higher division rates of daughters and from the exclusion of filamenting cells, as mothers tended to filament more often. Mortality over the 24 h experiment was negligible and is therefore not analysed; it plays no decisive role in the patterns described and aligns with findings under starvation conditions (Tuğrul *et al*., 2025).

As expected, growth rates were substantially higher in LB than in M9 or M9+ (Fig. 2a–c, Table S1). In addition, as previously recorded (Lindner *et al*., 2008; Steiner *et al*., 2019; Proenca *et al*., 2024; Wagener *et al*., 2025), daughter cells showed higher growth rates than mother cells in all three media. Contrary to general expectations of senescence, growth rates did not decline with age. In LB, growth rates even increased, while in M9 and M9+ they remained relatively stable across ages. Growth asymmetry, the difference in growth between mothers and daughters, remained constant in all three media, with LB showing higher asymmetry overall across ages (the three-way interaction [model 4] was not better supported than the two-way interactions [models 5 and 6]; Table S1).

**Fig. 2:**
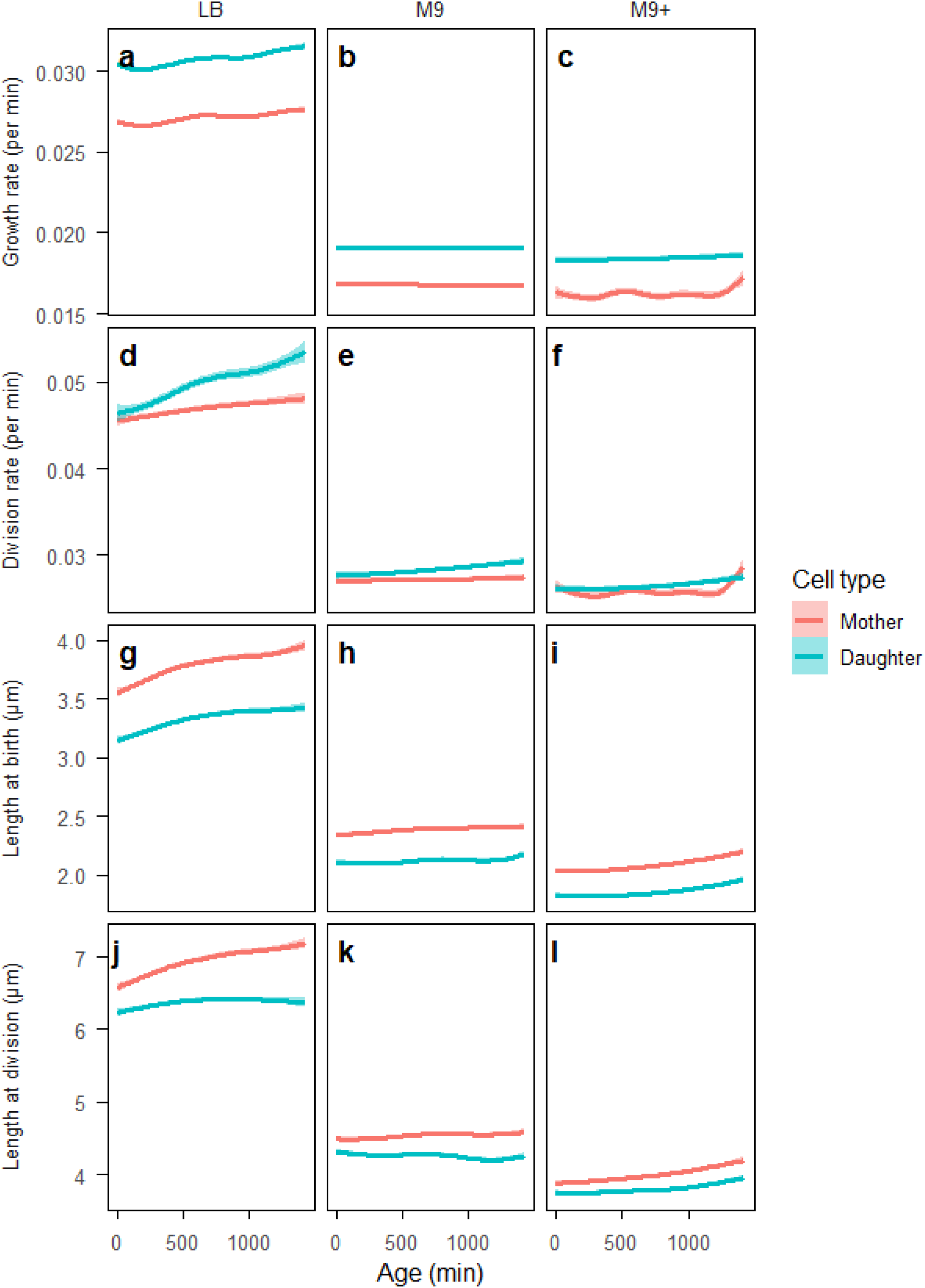
Growth rate (a-c), division rate (d-f), length at birth (g-i), length at division (j-l), for mother (red) and daughter (blue) cells under rich medium (LB; a,d,g,j), and minimal (M9; b,e,h,k), and minimal enriched (M9+: c,f,i,l) medium. Curves shown are fitted GAM models based on single-cell E. coli data. Ribbons are 95% CI around the mean curves.

**Fig. 3:**
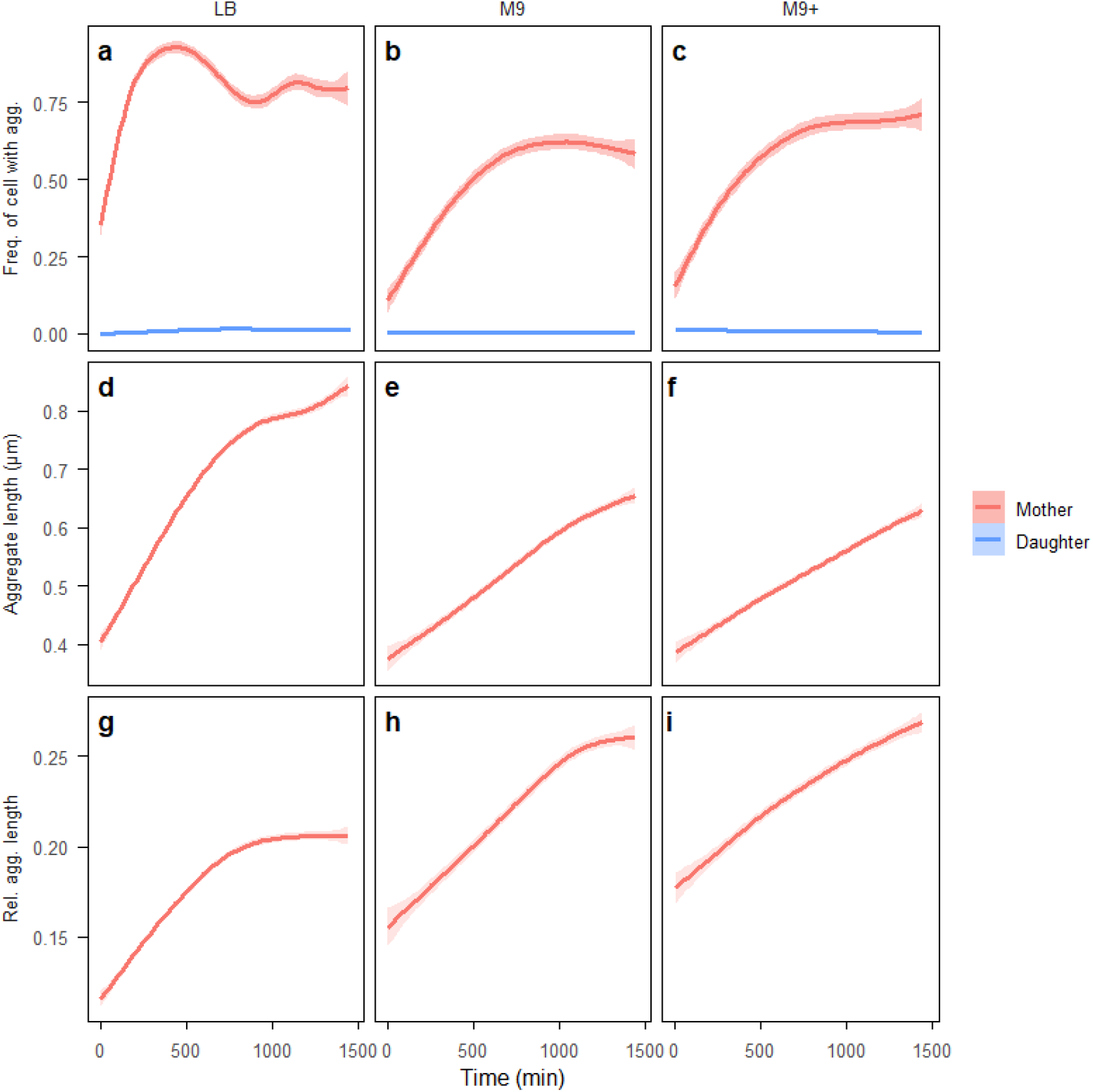
Proportion of cells with protein aggregates for mother (red) and daughter cells (blue) (a-c) under rich medium (LB), minimal (M9), and M9+ medium across time. Absolute aggregate length (d-f) and relative aggregate length (relative scaled to cell size at birth) (g-i) of mother cells under rich medium (LB), minimal (M9) and minimal enhanced (M9+) medium across time. Curves shown are fitted GAM models based on single-cell E. coli data. Ribbons are 95% CI around the mean curves.

Division rates were higher in LB than in M9 or M9+, as expected from the growth law (Schaechter *et al*., 1958) (Fig. 2d–f, Table S2). In agreement with previous studies, daughter cells showed higher division rates than mother cells (Lindner *et al*., 2008; Steiner *et al*., 2019; Proenca *et al*., 2024; Wagener *et al*., 2025). At the onset of the experiment, mother and daughter cells showed similar, though medium-specific, division rates, but with increasing age daughter cells increased their division rates faster than mother cells. Mothers showed rather constant division rates in M9 and M9+ (the three-way interaction [model 4] was as well supported as the two-way interaction [model 5]; Table S2). The increase in division rate of daughter cells led to increased asymmetry between mother and daughter cells with age.

The decline of function with age expected under senescence, expressed as slowed growth and division, was not observed in any of the media we tested. Daughter cells increased their division rates, but not their growth rates, faster with age than mother cells, suggesting that daughters born later improved in fitness while aging mothers did not improve (or declined slightly). In accordance with the division rate results, generation time (the time between consecutive divisions) followed the observed division rate pattern: it was shorter for daughter cells, shorter in LB than in M9, and decreased faster for daughter cells over consecutive divisions during the experiment (SI Fig. S1, Table S3).

The growth law (Schaechter *et al*., 1958) predicts that growth rates are positively correlated with cell size because of nutrient availability; hence, higher growth rates and larger cell sizes are expected in nutrient-rich conditions. The finding that growth and division patterns of mother and daughter cells were not directly correlated within media suggests that there might be age-dependent shifts in these growth law predictions, which should be generalizable to constant environments. Birth and division size patterns provide evidence for such shifts. In agreement with the growth law, overall cell sizes (length) were larger in LB than in M9 or M9+ (Fig. 2g–l, Tables S4 and S5). However, contrary to growth law expectations (Schaechter *et al*., 1958) but in agreement with previous observations (Mortier *et al*., 2023; Wagener *et al*., 2025), daughter cells in all three media were born at smaller sizes than mother cells (Fig. 2g–l), despite showing higher growth rates (Fig. 2a–c). Mothers and daughters increased in size at birth (size right after division) with age in LB and, to a lesser degree, in M9+, but not strongly in M9 (Fig. 2g–i). The size difference between mother and daughter cells at birth did not increase with age (no increased birth size asymmetry with age; the three-way interaction [model 4] was not better supported than the two-way interaction [model 5]; Table S4). This differed for size at division (size just before division), where the three-way interaction [model 4] was best supported (Table S5). With increasing age, mother cells tended to become larger and larger, while daughter cells did not increase strongly in length before division over the course of the experiment (Fig. 2j–l). An increase in cell size with age for mother cells (but less so for daughters) has been shown previously and related to the cumulative growth of aggregates of misfolded proteins. It also coincided with a decrease in growth in cells holding increasingly large protein aggregates (Wagener *et al*., 2025).

To better understand damage accumulation and protein aggregation as potential drivers of age-related growth, division, and cell size patterns, we quantified the aggregation of misfolded protein clusters using DnaK chaperones. These chaperones help to refold misfolded proteins accurately (Hu *et al*., 2022), prevent protein aggregation, and help to disassemble protein aggregates once they have formed (Winkler *et al*., 2010; Schramm *et al*., 2019). The amount and location of the fluorescent signal of these chaperones should approximate damage accumulation (Winkler *et al*., 2010; Wagener *et al*., 2025). As expected from rejuvenation, very few aggregates were observed in daughter cells at any age, while in mother cells the fraction of cells with aggregates increased with age before levelling off at older ages (Fig. 3a–c, Table S6). Because of the low frequency of aggregates in daughter cells, we report only mother cell patterns for protein aggregates below. More cells contained an aggregate in LB than in M9 or M9+ (Fig. 3a–c). Aggregates increased faster in size (measured as increase in length) in LB and reached larger overall sizes than in M9 or M9+ (Fig. 3d–f, Table S7). However, when aggregate size was scaled to cell size at birth (recall that cells in LB were larger; Fig. 2g–i), aggregates in LB occupied a relatively smaller area of the total cell (Fig. 3g–i, Table S8), that is, compared to their cell sizes, aggregates in LB were slightly smaller than in M9 and M9+. Nevertheless, relative to cell size, aggregates in LB still grew faster than those in M9 and M9+ (the slope of the relative aggregate size growth curve during the first half of the experiment in Fig. 3g is steeper than those in Fig. 3h and 3i). The potential burden, of the relative area an aggregate occupies within a cell, can be shown in reduced cell growth. Under M9 and M9+, cell growth reduces faster with increasing relative aggregate length, compared to LB (Fig. 4), which suggests that the cell growth cost of accumulating damage (relative aggregate length) is larger when resources are more limited (minimal medium) than when they are abundant (rich complex medium). Age (time of birth), depicted as different colored curves in Fig. 4, does not impact this decline in growth with relative aggregate length substantially (Table S9).

**Fig. 4:**
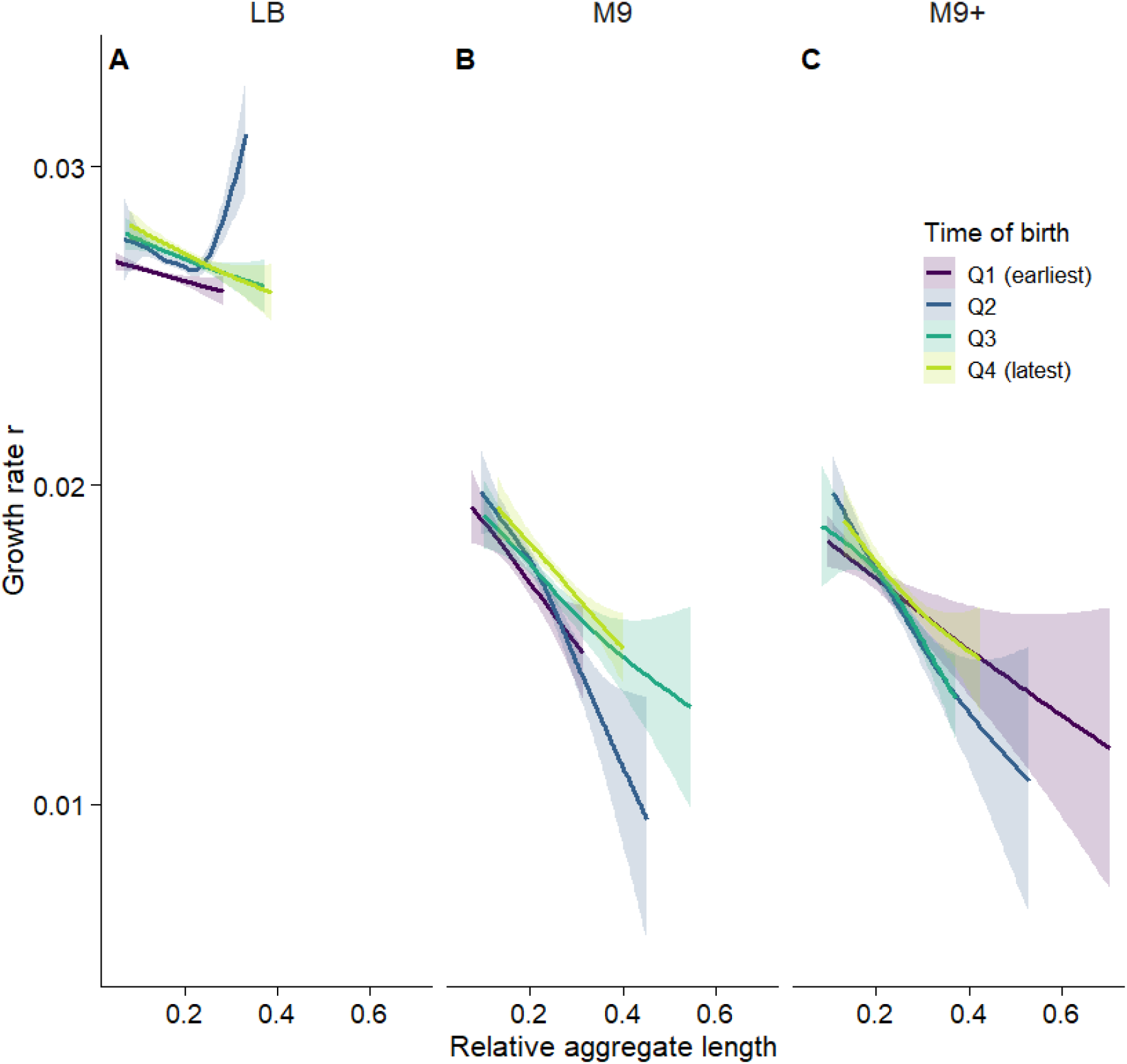
Relationship between growth rate r and relative aggregate length under A) rich medium (LB), B) minimal (M9), and C) M9+ medium across time. For better visibility time is categorized as time of birth quartiles depicted by different colored curves. Curves shown are fitted GAM models based on single-cell E. coli data. Ribbons are 95% CI around the mean curves.

## Discussion

General predictions about senescence, under which reproduction (growth and division) decline with age, were not met in our *E. coli* system or under the conditions we used. This contrasts with the universality of the theoretical understanding of the evolution of senescence (Hamilton, 1966), but is consistent with the more complex senescence patterns observed across the tree of life (Jones *et al*., 2014). Negative senescence, as seen in this study for growth and division (reproduction), has been proposed in revised theory that allows for improved fitness with increasing age (Vaupel *et al*., 2004). Negative senescence is thought to be associated with increasing size with age, which facilitates increased reproduction and reduced mortality in various animal and plant species and can thereby alter the direction of the selective forces shaping senescence. For instance, turtles increase in size with age, enabling increased reproduction (number of eggs laid) and reduced mortality. These increased fitness components might balance the expected increasing selective forces on senescence after the onset of reproduction (da Silva *et al*., 2022). In *E. coli*, despite the observed increase in size and division rates with age, the underlying causes that allow negative senescence under certain conditions might differ from those in multicellular organisms. The low mortality we observed in bacteria in the mother machine can favour negative senescence, as the selective forces due to mortality increase only weakly with age, but increases in reproduction would need to outcompete the disadvantages of increased generation times (note that here, generation time is used in the demographic sense of the mean age when the expected number of offspring produced over a lifespan is reached, not the doubling time or interdivision time used in microbiology). Further evidence that different reasoning applies to negative senescence in bacteria comes from the observation that larger bacterial cells (here, mother cells) do not show higher division rates, but rather the reverse. The negative senescence patterns we observe are likely driven by other, currently not understood mechanisms, and not by continued increases in size, as in various plants and animals.

Regarding our main question on caloric restriction slowed senescence or enrichment buffered senescence, the improved growth and division rates with age (Fig. 2a and d) do not match the initial expectations. Particularly in rich LB medium, we found improvements in growth that were not seen in minimal media, and improvements in division that were not seen to the same extent (Fig. 2b, c, e, f). These findings suggest that caloric restriction does not slow the senescence-driven decline of function. Rather, fitness improves with nutrient availability with age, which would align with lowered limitations under benign conditions (enrichment hypothesis) and heightened accumulation of age-related damage under caloric restriction. However, if protein aggregates are accepted as indicators of accumulating damage, damage accumulation should drive senescence (Maisonneuve *et al*., 2008; Schramm *et al*., 2019). Our observations suggest that in the rich medium more cells held aggregates, and the aggregates were larger and grew faster, indicating faster damage accumulation under benign conditions. These findings conflict with the enrichment hypothesis, which predicts reduced limitations, stress, and slowed damage accumulation under benign environmental conditions; however, aligning with the enrichments\ hypothesis, the relative area an aggregate occupies in the cell imposes a lower growth cost in rich media than in minimal media (Fig. 4). Some additional support for the enrichment hypothesis, and contrary to the predictions of caloric restriction enhancing effects comes from rejuvenation through asymmetric division. This rejuvenation (asymmetry) was stronger in the rich medium than in minimal media, as differences in division rates between mother and daughter cells increased faster in LB than in minimal media (Fig. 2d).

The mixed findings illustrate that neither hypothesis is unambiguously supported. In eukaryotic organisms, where caloric restriction has been shown to slow aging by delaying the decline in function with age across many species, the assumption is that caloric restriction causes a shift from growth to maintenance and repair. Accordingly, in minimal medium, growth is reduced and damage should accumulate more slowly. However, recall that the relative fraction of the cell occupied by the aggregate was larger in minimal media (Fig. 3g–i, Fig. 4). Further, the direct link between protein aggregates and fitness decline has been questioned, and our data indicate that growing aggregates might not directly impede fitness as often assumed. Cells with protein aggregates have been shown to survive better under stressful environments than cells lacking aggregates (Mortier *et al*., 2019).

The main question that remains is why bacteria, unlike many eukaryotic organisms from yeast to small mammals, might not benefit from caloric restriction. Caloric restriction should cause a shift from growth to maintenance and repair. Bacteria also reduce their growth, but the effects on survival or other fitness measures did not become apparent within the 24 h of our experiment, although they might become apparent later. From an evolutionary point of view, such potential later effects would be of little relevance, as growth and division rates early in life determine population fitness, i.e., population growth.

In eukaryotic organisms that show positive effects of caloric restriction, important molecular and biochemical mechanisms have been identified, including several major pathways. For instance, mTOR is a protein kinase that promotes growth and cell division. Low nutrient levels turn mTOR off, which stops unnecessary protein synthesis and triggers cellular cleanup (López-Lluch & Navas, 2016; Chung & Chung, 2019). *E. coli* and other prokaryotes do not possess mTOR. Instead, *E. coli* prevents the production of unnecessary proteins through a highly efficient, multi-layered regulatory network that shuts down genes whose products are not immediately needed (Espinosa *et al*., 2022). In addition, *E. coli* has no native insulin-like growth factor-1 (IGF-1) or mammalian-style IGF-1 signaling pathway, which is associated with caloric restriction in eukaryotes (Xu *et al*., 1995). Another regulator involved in caloric restriction in eukaryotic organisms is AMPK. It senses when cellular energy (ATP) is low, as under caloric restriction, and turns on processes that generate fresh energy and conserve existing resources (López-Lluch & Navas, 2016; Chung & Chung, 2019). Again, *E. coli* lacks AMPK and senses energy through other systems, such as the phosphotransferase system (PTS, in interplay with EI, HPr, and IIAᴳˡᶜ), cAMP–CRP (catabolite repression), and GlnB/GlnK (Chantranupong *et al*., 2015; Glosse & Föller, 2018). More recent work highlights amino acid–specific sensing mechanisms and endocrine mediators such as fibroblast growth factor 21 (FGF21) for caloric restriction enhancing effects in eucaryotes (Fan & Xu, 2026); again, *E. coli* does not have FGF21. The absence in prokaryotes of many of the molecular and biochemical factors involved in the positive effects of caloric restriction in eukaryotes might explain the differences in caloric restriction effects between eukaryotes and prokaryotes. Some factors that play a role in the lifespan-enhancing effects of caloric restriction in eukaryotes are also found in prokaryotes. For instance, sirtuins, proteins that protect DNA and regulate aging, are upregulated under low-calorie conditions in eukaryotes, where they reduce inflammation and stabilize metabolism (López-Lluch & Navas, 2016; Chung & Chung, 2019). *E. coli* has at least one sirtuin (CobB), compared with the multiple sirtuins of eukaryotes (Gallego-Jara *et al*., 2021), but CobB seems rather constantly expressed, or even supressed or downregulated when nutrients become scare, with most experiments have been done under starvation conditions (Boguszewska *et al*., 2026). In addition to presence and absence of these regulatory pathways, we need to consider physiological changes induced by the different media we explored. Growth in LB relies on catabolizing amino acids and peptides, while in M9 and M9+ growth relies on glucose and casamino acids, with glucose being usually the preferred carbon source. LB still yields faster growth because pre-formed amino acids and peptides bypass de novo biosynthetic bottlenecks. A more in-depth comparison of regulatory mechanisms across species is needed to understand better the differences in caloric restriction effects between eukaryotic and prokaryotic organisms.

## Conclusion

We found mixed evidence for and against the enrichment hypothesis in *E. coli*, and similarly mixed evidence against the caloric restriction hypothesis. The mechanisms underlying negative senescence, particularly under rich-medium conditions, likely differ from the size-related explanations proposed for multicellular organisms. The negative senescence observed under benign conditions comes with increased accumulation of damage, suggesting that the negative effects of damage accumulation might not be severe, or are simply outweighed by the positive effects of increased growth and division. The reason why bacteria might not benefit from caloric restriction as many eukaryotic organisms do may lie in prokaryotes lacking many of the molecular and biochemical pathways that appear to be crucial for caloric restriction effects in eukaryotes, and that prokaryotes might be flexible in switching metabolic pathways and carbon sources. A more careful comparison of such pathways, together with a broader investigation of caloric restriction effects in other bacterial species and archaea, will improve our understanding of the evolutionary shaping of optimal caloric intake.

## Acknowledgements

We thank Abram Aertsen for providing the DnaK-msfGFP construct and for comments on the manuscript.

## Data Availability

Zenodo

## Ethical approval

not applicable

## Author Contribution

EGS: Data collection and curation, Formal analysis, Investigation, Visualization, Writing – review and editing; AN: Data collection and curation, Investigation, Methodology, Supervision, Writing – review and editing; MT: Data curation, Methodology, Software, Writing – review and editing; AMP: Data curation, Formal analysis, Methodology, Visualization, Writing – review and editing, Writing – review and editing; UKS Conceptualization, Formal Analysis, Funding acquisition, Methodology, Investigation, Visualization, Supervision, Writing – original draft, Writing – review and editing.

