## Supplemental Information Tables S1-S7 and Fig. S1 for "Nutrient dependency of aging in *Escherichia coli* bacteria"


Table S1: Model selection for growth rate (normal distributed errors)

| | r~ | df | AIC | ΔAIC |
|---|---|---|---|---|
| 1 | cell_type + media + s(time.of.birth, by = interaction(cell_type, media)) | 34,85 | -472740 | 509,46 |
| 2 | cell_type + media + s(time.of.birth) + s(time.of.birth, by = interaction(cell_type, media)) | 19,95 | -472759 | 490,1 |
| 3 | cell_type * media + s(time.of.birth, by = interaction(cell_type, media)) | 37,37 | -473200 | 48,74 |
| 4 | cell_type * media + s(time.of.birth) + s(time.of.birth, by = interaction(cell_type, media)) | 22,17 | -473218 | 30,61 |
| **5** | cell_type * media + s(time.of.birth, by = (cell_type)) + s(time.of.birth, by = (media)) | 30,48 | -473249 | 0 |
| 6 | cell_type * media + s(time.of.birth) + s(time.of.birth, by = (cell_type)) + s(time.of.birth, by = (media)) | 29,99 | -473246 | 2,92 |
| 7 | cell_type + media + s(time.of.birth, by = (cell_type)) + s(time.of.birth, by = (media)) | 30,04 | -472788 | 461,37 |
| 8 | cell_type * media + s(time.of.birth) + s(time.of.birth, by = cell_type) | 16,37 | -473127 | 122,07 |
| 9 | cell_type * media + s(time.of.birth) + s(time.of.birth, by = media) | 30,41 | -473243 | 6,04 |
| 10 | cell_type + s(time.of.birth, by = cell_type) | 13,09 | -407069 | 66179,55 |
| 11 | media + s(time.of.birth) + s(time.of.birth, by = media) | 20,08 | -465265 | 7983,52 |
| 12 | cell_type * media + s(time.of.birth) | 15,15 | -473125 | 124,04 |
| 13 | cell_type + media + s(time.of.birth) | 13,15 | -472669 | 580,13 |
| 14 | cell_type + s(time.of.birth) | 11,6 | -407072 | 66176,8 |
| 15 | media + s(time.of.birth) | 12,02 | -465167 | 8082,4 |

Table S2: Model selection for division rate (family=Gamma(link=log))

| | division_rate~ | df | AIC | ΔAIC |
|---|---|---|---|---|
| 1 | cell_type + media + s(time.of.birth, by = interaction(cell_type, media)) | 32,72 | -374783 | 43,41 |
| 2 | cell_type + media + s(time.of.birth) + s(time.of.birth, by = interaction(cell_type, media)) | 25,91 | -374797 | 28,74 |
| 3 | cell_type * media + s(time.of.birth, by = interaction(cell_type, media)) | 34,98 | -374810 | 15,92 |
| 4 | cell_type * media + s(time.of.birth) + s(time.of.birth, by = interaction(cell_type, media)) | 28,17 | -374825 | 1,13 |
| 5 | cell_type * media + s(time.of.birth, by = (cell_type)) + s(time.of.birth, by = (media)) | 32 | -374826 | 0 |
| 6 | cell_type * media + s(time.of.birth) + s(time.of.birth, by = (cell_type)) + s(time.of.birth, by = (media)) | 23,8 | -374821 | 4,74 |
| 7 | cell_type + media + s(time.of.birth, by = (cell_type)) + s(time.of.birth, by = (media)) | 29,92 | -374799 | 26,68 |
| 8 | cell_type * media + s(time.of.birth) + s(time.of.birth, by = cell_type) | 17,66 | -374762 | 63,74 |

| | | | | |
|---|---|---|---|---|
| 9 | cell_type * media + s(time.of.birth) + s(time.of.birth, by = media) | 21,64 | -374784 | 41,6 |
| 10 | cell_type + s(time.of.birth, by = cell_type) | 13,74 | -331766 | 43060,42 |
| 11 | media + s(time.of.birth) + s(time.of.birth, by = media) | 18,05 | -374420 | 405,95 |
| 12 | cell_type * media + s(time.of.birth) | 15,4 | -374727 | 99,54 |
| 13 | cell_type + media + s(time.of.birth) | 13,4 | -374704 | 122,31 |
| 14 | cell_type + s(time.of.birth) | 11,65 | -331746 | 43080,56 |
| 15 | media + s(time.of.birth) | 12,39 | -374359 | 467,41 |

Table S3: Model selection for generation time (family=Gamma(link=log))

| | gen_time~ | df | AIC | ΔAIC |
|---|---|---|---|---|
| 1 | cell_type + media + s(time.of.birth, by = interaction(cell_type, media)) | 32,3 | 404465,5 | 73,81 |
| 2 | cell_type + media + s(time.of.birth) + s(time.of.birth, by = interaction(cell_type, media)) | 29,67 | 404454,9 | 63,21 |
| 3 | cell_type * media + s(time.of.birth, by = interaction(cell_type, media)) | 34,32 | 404440,7 | 49,01 |
| 4 | cell_type * media + s(time.of.birth) + s(time.of.birth, by = interaction(cell_type, media)) | 31,25 | 404429,7 | 38,05 |
| 5 | cell_type * media + s(time.of.birth, by = (cell_type)) + s(time.of.birth, by = (media)) | 28,62 | 404396,7 | 5,06 |
| 6 | cell_type * media + s(time.of.birth) + s(time.of.birth, by = (cell_type)) + s(time.of.birth, by = (media)) | 30,2 | 404391,7 | 0 |
| 7 | cell_type + media + s(time.of.birth, by = (cell_type)) + s(time.of.birth, by = (media)) | 28,91 | 404416,6 | 24,88 |
| 8 | cell_type * media + s(time.of.birth) + s(time.of.birth, by = cell_type) | 17,2 | 404489,3 | 97,65 |
| 9 | cell_type * media + s(time.of.birth) + s(time.of.birth, by = media) | 29,66 | 404435,8 | 44,1 |
| 10 | cell_type + s(time.of.birth, by = cell_type) | 12,89 | 444646,7 | 40255,01 |
| 11 | media + s(time.of.birth) + s(time.of.birth, by = media) | 25,73 | 404725,6 | 333,93 |
| 12 | cell_type * media + s(time.of.birth) | 15,41 | 404531,8 | 140,13 |
| 13 | cell_type + media + s(time.of.birth) | 13,41 | 404549,9 | 158,24 |
| 14 | cell_type + s(time.of.birth) | 11,76 | 444662,3 | 40270,65 |
| 15 | media + s(time.of.birth) | 12,41 | 404823,6 | 431,94 |

Table S4: Model selection for length at birth (normal distributed errors)

| | len.at.birth~ | df | AIC | ΔAIC |
|---|---|---|---|---|
| 1 | cell_type + media + s(time.of.birth, by = interaction(cell_type, media)) | 29,98 | 61853,37 | 830,06 |
| 2 | cell_type + media + s(time.of.birth) + s(time.of.birth, by = interaction(cell_type, media)) | 32,76 | 61839,88 | 816,57 |
| 3 | cell_type * media + s(time.of.birth, by = interaction(cell_type, media)) | 32,6 | 61053,77 | 30,46 |
| 4 | cell_type * media + s(time.of.birth) + s(time.of.birth, by = interaction(cell_type, media)) | 34,44 | 61041,28 | 17,97 |
| 5 | cell_type * media + s(time.of.birth, by = (cell_type)) + s(time.of.birth, by = (media)) | 28,92 | 61024,18 | 0,88 |
| 6 | cell_type * media + s(time.of.birth) + s(time.of.birth, by = (cell_type)) + s(time.of.birth, by = (media)) | 27,82 | 61023,31 | 0 |
| 7 | cell_type + media + s(time.of.birth, by = (cell_type)) + s(time.of.birth, by = (media)) | 27,65 | 61823,86 | 800,56 |
| 8 | cell_type * media + s(time.of.birth) + s(time.of.birth, by = cell_type) | 17,18 | 61424,7 | 401,4 |
| 9 | cell_type * media + s(time.of.birth) + s(time.of.birth, by = media) | 25,9 | 61033,78 | 10,47 |
| 10 | cell_type + s(time.of.birth, by = cell_type) | 12,72 | 134836,2 | 73812,92 |

| | | | | |
|---|---|---|---|---|
| 11 | media + s(time.of.birth) + s(time.of.birth, by = media) | 22,21 | 69498,44 | 8475,13 |
| 12 | cell_type * media + s(time.of.birth) | 15,3 | 61435,55 | 412,25 |
| 13 | cell_type + media + s(time.of.birth) | 13,28 | 62209,32 | 1186,02 |
| 14 | cell_type + s(time.of.birth) | 11,69 | 134834,3 | 73811,04 |
| 15 | media + s(time.of.birth) | 12,14 | 69821,1 | 8797,8 |

Table S5: Model selection for length at division (normal distributed errors)

| | len.at.div~ | df | AIC | ΔAIC |
|---|---|---|---|---|
| 1 | cell_type + media + s(time.of.birth, by = interaction(cell_type, media)) | 30,77 | 126089,4 | 642,44 |
| 2 | cell_type + media + s(time.of.birth) + s(time.of.birth, by = interaction(cell_type, media)) | 30,87 | 126078,2 | 631,24 |
| 3 | cell_type * media + s(time.of.birth, by = interaction(cell_type, media)) | 32,42 | 125457,8 | 10,91 |
| 4 | cell_type * media + s(time.of.birth) + s(time.of.birth, by = interaction(cell_type, media)) | 33,42 | 125446,9 | 0 |
| 5 | cell_type * media + s(time.of.birth, by = (cell_type)) + s(time.of.birth, by = (media)) | 26,43 | 125473,4 | 26,45 |
| 6 | cell_type * media + s(time.of.birth) + s(time.of.birth, by = (cell_type)) + s(time.of.birth, by = (media)) | 26,16 | 125470,5 | 23,57 |
| 7 | cell_type + media + s(time.of.birth, by = (cell_type)) + s(time.of.birth, by = (media)) | 25,29 | 126096,6 | 649,68 |
| 8 | cell_type * media + s(time.of.birth) + s(time.of.birth, by = cell_type) | 15,83 | 125718,2 | 271,3 |
| 9 | cell_type * media + s(time.of.birth) + s(time.of.birth, by = media) | 25,36 | 125592,3 | 145,4 |
| 10 | cell_type + s(time.of.birth, by = cell_type) | 12,45 | 197620,9 | 72173,93 |
| 11 | media + s(time.of.birth) + s(time.of.birth, by = media) | 21,43 | 129175,3 | 3728,34 |
| 12 | cell_type * media + s(time.of.birth) | 14,53 | 125837,9 | 391,02 |
| 13 | cell_type + media + s(time.of.birth) | 12,51 | 126408,6 | 961,65 |
| 14 | cell_type + s(time.of.birth) | 11,4 | 197638,8 | 72191,87 |
| 15 | media + s(time.of.birth) | 11,45 | 129394,3 | 3947,41 |

Table S6: Model selection for aggregate frequency (family = binomial(link = "logit"))

| | has.agg~ | df | AIC | ΔAIC |
|---|---|---|---|---|
| 1 | cell_type + media + s(time.of.birth, by = interaction(cell_type, media)) | 30,45 | 25988,55 | 51,45 |
| 2 | cell_type + media + s(time.of.birth) + s(time.of.birth, by = interaction(cell_type, media)) | 24,74 | 25980,59 | 43,49 |
| 3 | cell_type * media + s(time.of.birth, by = interaction(cell_type, media)) | 30,92 | 25937,1 | 0 |
| 4 | cell_type * media + s(time.of.birth) + s(time.of.birth, by = interaction(cell_type, media)) | 29,96 | 25939,91 | 2,81 |
| 5 | cell_type * media + s(time.of.birth, by = (cell_type)) + s(time.of.birth, by = (media)) | 27,78 | 25989,7 | 52,6 |
| 6 | cell_type * media + s(time.of.birth) + s(time.of.birth, by = (cell_type)) + s(time.of.birth, by = (media)) | 27,8 | 25989,73 | 52,64 |
| 7 | cell_type + media + s(time.of.birth, by = (cell_type)) + s(time.of.birth, by = (media)) | 25,87 | 26015,32 | 78,22 |
| 8 | cell_type * media + s(time.of.birth) + s(time.of.birth, by = cell_type) | 18,49 | 26412,69 | 475,59 |
| 9 | cell_type * media + s(time.of.birth) + s(time.of.birth, by = media) | 21,89 | 26013,9 | 76,8 |
| 10 | cell_type + s(time.of.birth, by = cell_type) | 14,69 | 28539,99 | 2602,89 |

| | | | | |
|---|---|---|---|---|
| 11 | media + s(time.of.birth) + s(time.of.birth, by = media) | 19,39 | 51390,35 | 25453,25 |
| 12 | cell_type * media + s(time.of.birth) | 13,91 | 26421,02 | 483,92 |
| 13 | cell_type + media + s(time.of.birth) | 11,9 | 26457,35 | 520,26 |
| 14 | cell_type + s(time.of.birth) | 10,17 | 28544,4 | 2607,3 |
| 15 | media + s(time.of.birth) | 9,99 | 51653,12 | 25716,02 |

Table S7: Model selection for aggregate length (normal distributed errors)

| | agg.length~ | df | AIC | ΔAIC |
|---|---|---|---|---|
| 1 | media + s(time.of.birth, by = media) | 15,22 | -21275,7 | 0 |
| 2 | media + s(time.of.birth) | 9,91 | -20661,1 | 614,63 |
| 3 | 1 + s(time.of.birth) | 7,46 | -14510,1 | 6765,68 |

Table S8: Model selection for relative aggregate length (normal distributed errors)

| | I(agg.length/len.at.birth)~ | df | AIC | ΔAIC |
|---|---|---|---|---|
| 1 | media + s(time.of.birth, by = media) | 17,23 | -44941,3 | 0 |
| 2 | media + s(time.of.birth) | 9,18 | -44801,7 | 139,61 |
| 3 | 1 + s(time.of.birth) | 7,02 | -42116,7 | 2824,67 |

Table S9: Model selection for relative aggregate length against growth rate across time (normal distributed errors)

| | r~ | df | AIC | ΔAIC |
|---|---|---|---|---|
| 1 | media + s(time.of.birth, by = media) + s(I(agg.length/len.at.birth), by = media) | 19,23 | -111429,4 | 0 |
| 2 | media + s(time.of.birth) + s(I(agg.length/len.at.birth), by = media) | 14,79 | -111420,1 | 9,33 |
| 3 | media + s(time.of.birth, by = media) + s(I(agg.length/len.at.birth)) | 23,16 | -111350,7 | 78,7 |
| 4 | media + s(time.of.birth) + s(I(agg.length/len.at.birth)) | 15,21 | -111326,2 | 103,19 |
| 5 | media + s(I(agg.length/len.at.birth), by = media) | 7,28 | -111251,7 | 177,77 |
| 6 | media + s(time.of.birth, by = media) | 19,84 | -110850,6 | 578,86 |
| 7 | 1 + s(time.of.birth, by = media) + s(I(agg.length/len.at.birth), by = media) | 31,87 | -108200,7 | 3228,68 |

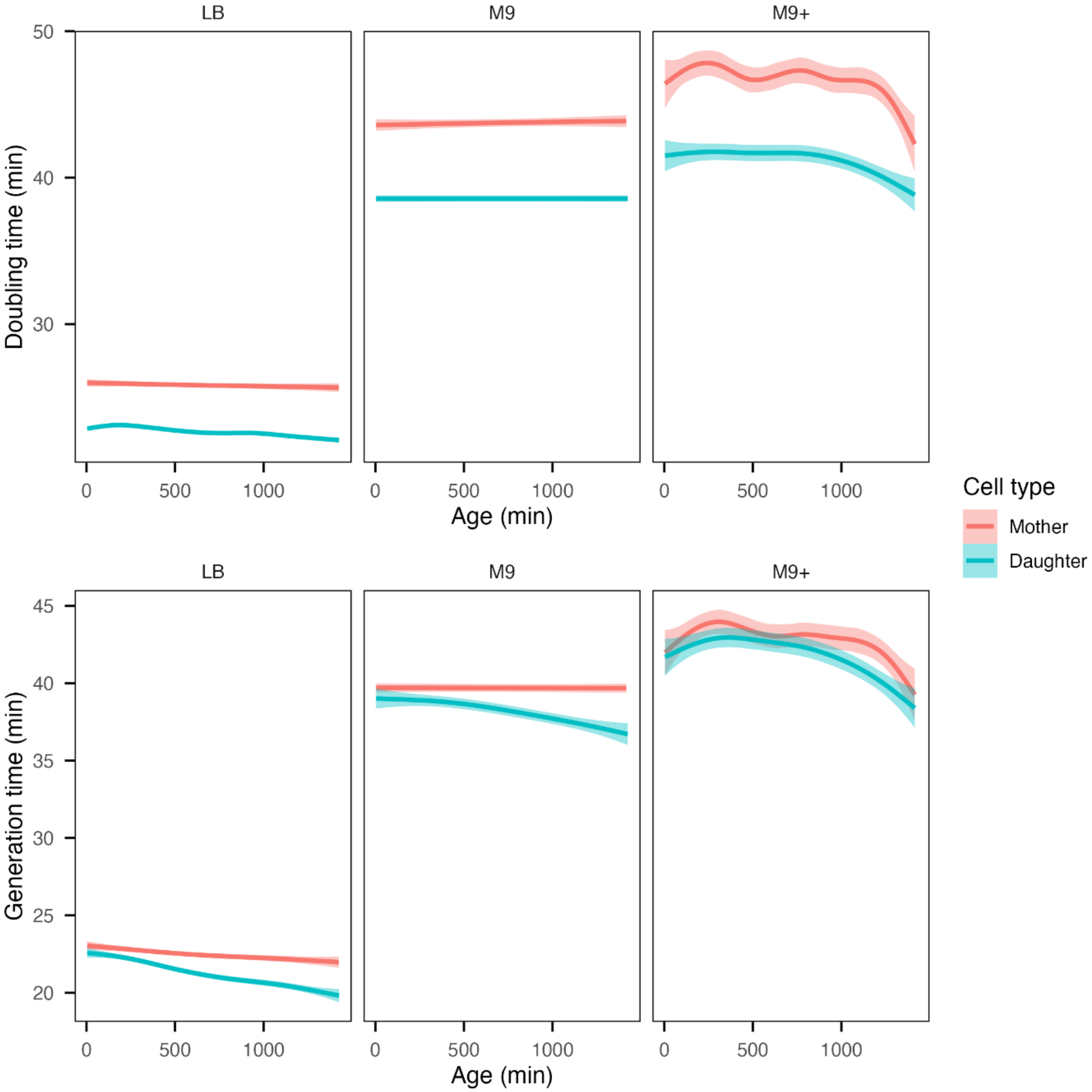

LB
M9
M9+
Doubling time (min)
50
40
30
0
500
1000
0
500
1000
0
500
1000
Age (min)
Cell type
Mother
Daughter
LB
M9
M9+
Generation time (min)
45
40
35
30
25
20
0
500
1000
0
500
1000
0
500
1000
Age (min)

Fig. S1: Doubling time and generation time, for mother (red) and daughter (blue) cells under rich medium (LB), and minimal (M9), and minimal enriched (M9+) medium. Curves shown are fitted GAM models based on single-cell E. coli data. Ribbons are 95% CI around the mean curves.
